# TopGAE: A topology-informed regulatory influence-weighted graph autoencoder for gene regulatory network reconstruction from single-cell transcriptomics

**DOI:** 10.64898/2026.12.07.771964

**Authors:** Shreyansh Priyadarshi, Kedar Natarajan

**Affiliations:** School of Biological Sciences, University of Southampton, Southampton, UK; Trivedi School of Biosciences, Ashoka University, Sonipat, India

**Keywords:** gene regulatory networks, single-cell RNA sequencing, graph autoencoder, link prediction, transcription factor perturbation

## Abstract

Reconstructing directed gene regulatory networks (GRNs) from single-cell RNA sequencing (scRNA-seq) data is difficult due to technical dropout, high sparsity and cellular heterogeneity. While supervised graph neural networks and autoencoder can leverage incomplete prior networks for representation learning, they aggregate neighbour embeddings, mask individual TF-influence on target genes and overfit these sparse priors over expression variation. Here, we present a topology-informed graph autoencoder (TopGAE) for directed GRN inference from single-cell transcriptomics. TopGAE scores each observed TF-gene edge using two constrained quantities derived from their joint representations (i) an allocation coefficient, normalised over the TFs of each target and (ii) positive, bound factor that independently modulates interaction strength. By keeping TF and gene embedding separate, TopGAE preserves regulatory asymmetry where target genes can pass messages back to their TFs. Furthermore, TopGAE includes a link-prediction-decoder that is optimised together with a feature decoder to reconstruct masked expression profiles, such that latent space retains both network topology and transcriptional state. Using simulated data, TopGAE recovered held-out interactions across six trajectory topologies and three network densities. Applying TopGAE to curated scRNA-seq data in 42 configurations, it provided highest performance (AUROC, AUPRC) among eight different methods, and under cell– and GRN-edge subsampling. Across hESC perturbations (13 TF-knockdown, 36 TF-overexpression), TopGAE scored higher perturbation-induced differential expression performance than with ChIP-seq prior alone. TopGAE offers a practical approach for integrating incomplete chromatin-priors with noisy single-cell expression profiles to infer context-specific regulatory interactions.

## Introduction

Single-cell RNA sequencing (scRNA-seq) has enabled the discovery of new cell types and a better understanding of cellular heterogeneity and dynamic regulation^1^. Underlying this dynamic regulation, gene regulatory networks (GRNs) describe directed regulatory relationships between transcription factors (TFs) and target genes, providing a framework to understand transcriptional programmes that drive cellular identity, differentiation and disease^2,3^. As the dynamic TF-targets interactions cannot be observed directly, therefore GRNs must be inferred from single-cell RNA sequencing (scRNA-seq) profiles together with incomplete prior knowledge^3,4^. Benchmarking of GRN inference methods on scRNA-seq data has shown that performance varies with cell-type, dataset characteristics, network topology and method-specific assumptions^5,6^. The popular approaches include regression-based methods (GENIE3, GRNBoost2) that use per-gene feature selection with tree ensembles or gradient boosting^7,8^; information-theoretic methods (PIDC^9^, TENET^10^, scMTE^11^) that quantify multivariate dependencies without parametric assumptions and correlation-based (SCENIC^12^) that combines co-expression with cis-regulatory motif enrichment to define TF-regulon. These unsupervised and regression-based strategies rely on observational expression statistics and have no native way to use known-network topology (priors) during representation learning.

Recently deep representation learning methods using partial prior knowledge have been developed for supervised TF-target link prediction. The pairwise expression models (CNNC^13^, DGRNS^14^, STGRNS^15^) convert the count matrix into expression motifs or correlation vectors, which are processed by convolutional, recurrent or transformer architectures. Graph attention methods (GENELink^27^) and graph autoencoders (GAEs, GAEDGRN^16^) add topological context to the node embeddings. GAEDGRN^16^ frames GRN reconstruction as latent graph recovery using gene-importance weighting and random-walk regularisation to preserve TF-target asymmetry.

Despite these advances, message encoding in graph-based GRN methods mostly aggregates general node embeddings, which leaves the contribution of individual TF-target edges under-parameterized^17^. GENELink computes attention over incoming neighbourhood and GAEDGRN handles directionality in its decoder, but neither separates how influence is apportioned among the TFs of a gene (or the targets of a TF) from the strength of each interaction. Because these methods are trained to recover known links, they can also fit their embeddings to sparse prior edges and discard continuous expression^18,19^. Here we present TopGAE, a topology-informed graph autoencoder that addresses these limitations. TopGAE scores each observed TF-target edge with an allocation coefficient, normalised over the incoming TFs of each target gene and a positive, bound factor that modulates the strength of the interaction independently. TF and gene embeddings are kept separate to preserve asymmetry and allow target genes to send messages back to TFs. The prior network enters through role-specific residual gates that use structural descriptors of the network and a masked-expression reconstruction objective, is optimised together with the TF-gene link-prediction decoder so that the latent space keeps both network structure and expression information. We evaluate TopGAE on two different sets of simulated data with known ground truth (dyngen^20^, SERGIO^21^), benchmark it against seven published methods on curated BEELINE^5^ datasets and apply to human embryonic stem cells (hESCs) measuring concordance in transcriptional response to 13 CRISPRi TF knockdown^22^ and 36 TF overexpression^23^.

## Results

### Overview of TopGAE

TopGAE integrates scRNA-seq with a partially observed reference network to score directed TF-gene interactions among all measured genes (Fig. 1A). It is a transductive GRN predictor, *i.e.* the observed part of network guides inference for all measured gene pairs (TF-gene, gene-gene), while validation and test edges are held out of both training and message passing. Because a TF can regulate other TFs, but can also be a target; TopGAE gives each gene a separate source (outgoing) and target (incoming) representations (Step 1, Fig. 1). Four structural descriptors are computed from the training edges for every gene: (i) log out-degree, (ii) log in-degree and (iii) the hub and (iv) authority scores of the hyperlink-induced topic search (HITS) algorithm^24^. The role-specific gates are learned by combining the four-descriptors with expression embeddings, so genes can be up– or down-weighted according to their position in the reference network (Step 2, Fig. 1). We note that gates are predictive weights and not a measure of biological importance. The message encoding uses two scores per training edge, both computed from the pair of gated embeddings. The S1-score is a softmax over the incoming TFs of each target gene and is a measure of relative contribution of each TF to its targets. The S2-score is a factor between 0 and 2 that scales the individual message (TF-to-its-targets). In the reverse pass, the same S1 logits are normalised over the outgoing targets of each TF, so that TF embeddings also receive information from their targets without adding reciprocal edges (Step 2, Fig. 1). Next, the source and target embeddings are projected into latent spaces and scored with an asymmetric bilinear decoder (Step 3, Fig. 1). Furthermore in a second pass, 20% of genes are masked in source and target, and a shared feature decoder reconstructs their expression; this loss is added to the link-prediction loss (Step 3, Fig. 1). The predictions are the decoder logits for held-out gene pairs. S1-scores and S2-scores only exist on training edges and are not predictions (Step 4. Fig. 1). We evaluate predictions using Area under the receiver operating characteristic curve (AUROC) and Area under the precision-recall curve (AUPRC), under a directed edge holdout scheme, without grouping reciprocal pairs. The model checkpoints are selected using validation AUPRC prior to final evaluation on the held-out test set.

**Figure 1.**
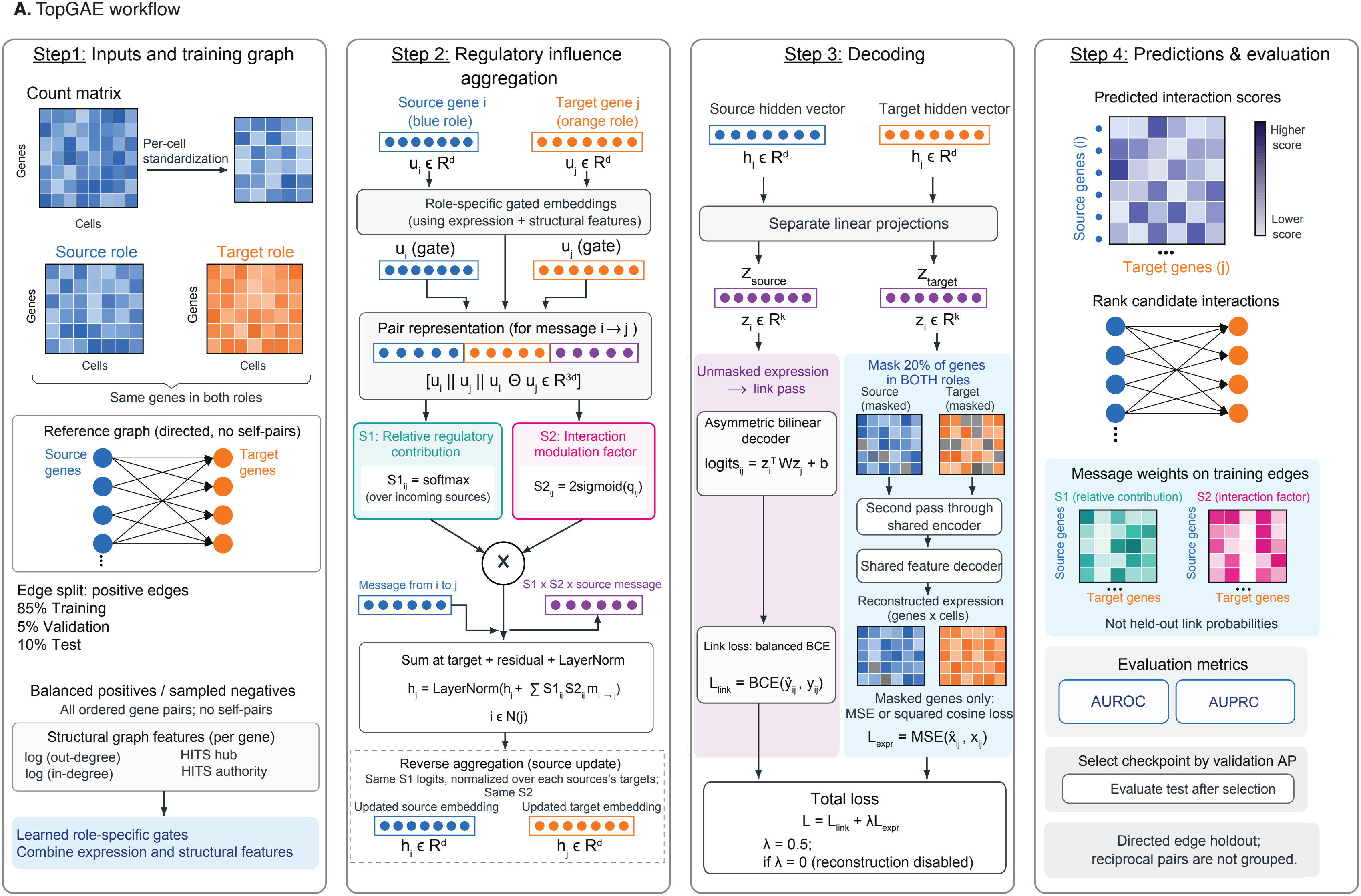
TopGAE workflow. Step 1 Inputs and training graph: The count matrix is standardised per cell and supplied twice, as source-role (TF) and target-role gene × cell matrices over the same genes. Reference edges are directed and exclude self-pairs; positive edges are split 85% training, 5% validation and 10% test and each split is paired with an equal number of sampled negative gene pairs. Four structural features per gene (log out-degree, log in-degree, HITS hub and authority scores) are computed from training-positive edges and feed role-specific gates. Step 2 Influence aggregation: For each training edge *i* → *j*, the pair representation is passed to two scoring networks: S1, a softmax over the incoming TFs of target *j* and S2, a modulation factor. The message from *i* to *j* is weighted by *S*1*_i_*_j_ × *S*2*_i_*_j_, summed at the target and combined with a residual transformation and layer normalisation. A reverse pass updates source embeddings with S1 logits normalised over each TF’s outgoing targets and the same S2. Step 3 Decoding: The source and target embeddings are projected linearly and scored by an asymmetric bilinear decoder (link pass, unmasked expression). In the second pass, 20% of genes are masked in both roles and a shared feature decoder reconstructs their expression (MSE or squared cosine loss, masked genes only). The total loss is ℒ_link_ + *λ* ℒ_expr_ with *λ* = 0.5. Step 4 Predictions and evaluation: Candidate interactions are ranked by decoder logit. S1 and S2 are message weights on training edges and not link probabilities for held-out pairs. Performance is measured by AUROC and AUPRC; the checkpoint is selected on validation AUPRC.

### TopGAE recovers held-out interactions in simulated data

We first asked whether TopGAE recovers held-out TF-gene edges when the true network is known. We utilized dyngen^20^ to simulate six topologies and GRNs (bifurcating, branching, converging, cycling, linear, trifurcating; Fig. 2A, S1A-L), and computed TopGAE performance across 5 runs for each topologies. We observed that median AUROC was highest for linear (0.987 ± 0.006), followed by cycling (0.978 ± 0.015), bifurcating (0.977 ± 0.009), converging (0.975 ± 0.007), branching (0.963 ± 0.007) and trifurcation (0.959 ± 0.009) (Fig. 2B). The AUPRC largely mirrored AUROC, with high performance for linear (0.987 ± 0.008), followed by converging (0.974 ± 0.023), bifurcating (0.972 ± 0.017), cycling (0.970 ± 0.041), branching (0.940 ± 0.013) and trifurcating (0.925 ± 0.014) (Fig. 2B). We found that there was large variance in the result of cycling topology across runs, which may be attributed to the sparse inter-network of the underlying GRN (Fig. S1G-H), where feedback loops introduce additional complexity and make the reconstruction of consistent regulatory interactions more challenging.

**Figure 2.**
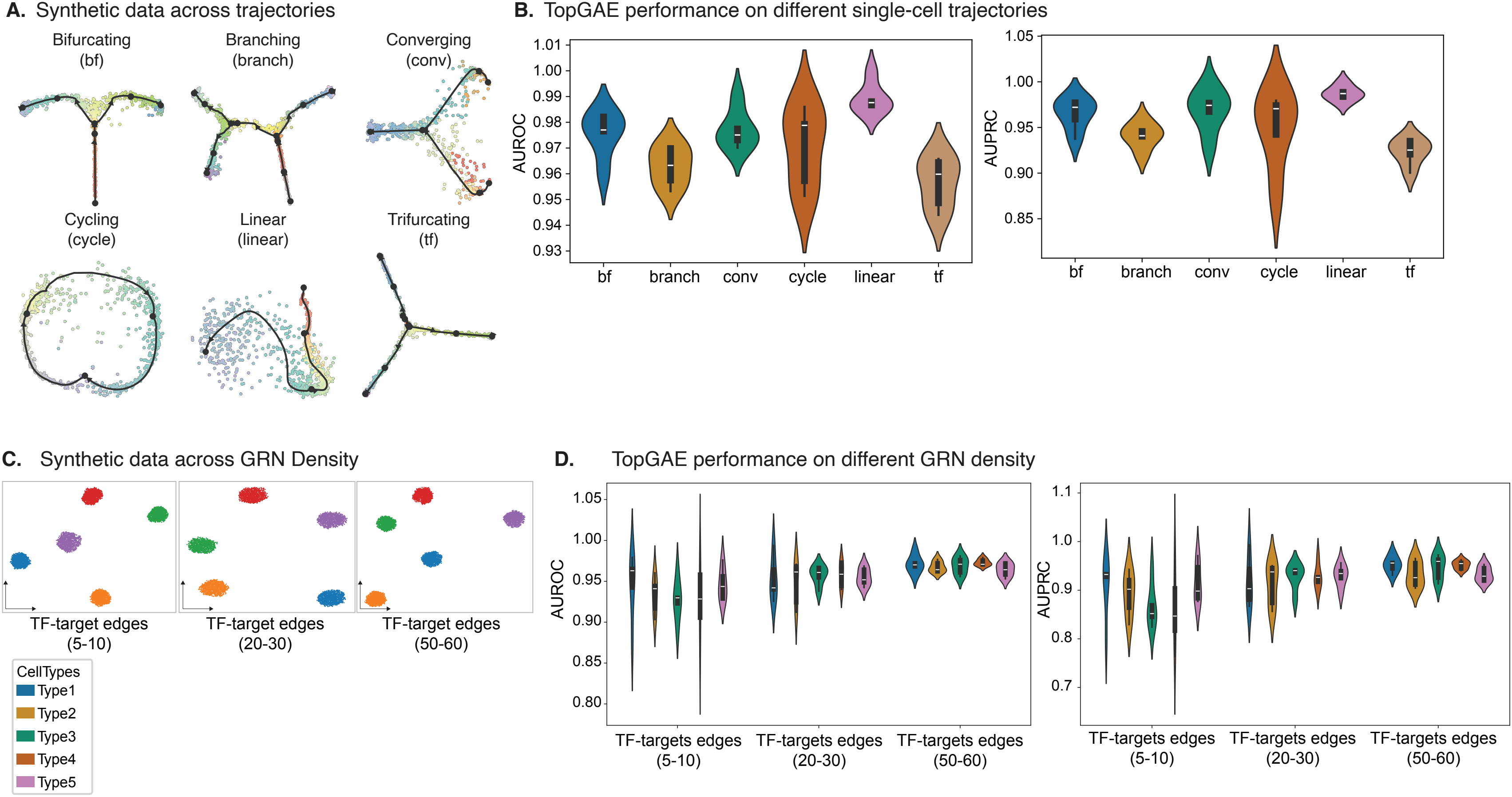
Recovery of held-out interactions in simulated data. (A) Dyngen-simulated cells for six trajectory topologies (bifurcating, bf; branching, branch; converging, conv; cycling, cycle; linear; trifurcating, tf), coloured by simulated cell state with the backbone trajectory overlaid. (B) TopGAE AUROC (left) and AUPRC (right) for the six topologies. Violins show the distribution over five runs (seeds 42-46) on one simulated dataset per topology; box plots show median and interquartile range. (C) UMAP of SERGIO-simulated cells for three network density, coloured by cell types. (D) TopGAE AUROC (left) and AUPRC (right) on SERGIO networks of low, medium and high density (5-10, 20-30 and 50-60 targets per TF) for five simulated cell types (Type 1-5), with the structural gates disabled. Violins and box plots as in B.

We next investigated TopGAE performance across synthetic data^21^ modelled across five cell types with low-, medium– and high-density networks (5-10, 20-30 and 50-60 targets-per-TF, Fig. 2C). As expected, the cell types partitioned well in low dimensional space, but the TF-target edges were markedly different contributing to their underlying dynamic regulation. To evaluate the entire model, we used the scRNA-seq expression instead of structural feature (in role-specific gated embedding computation, Step 2, Fig. 1) because TF-target density effect can be overfitted by structural feature alone, and risk misclassification. We observed the median AUROC was highest for high– (0.970 ± 0.008), followed by medium– (0.958 ± 0.018), and low– (0.940 ± 0.031) density networks, indicating that TopGAE recovers GRNs based on expression variation (instead of structural features alone) (Fig. 2D, Table S1). As expected, the variance was highest for low-, followed by medium– and high– (Fig. 2D). The AUPRC followed the same trend with highest median value for high– (0.945 ± 0.020), followed by medium– (0.934 ± 0.033), and low– (0.898 ± 0.057) density networks (per run performance in Table S1). The higher performance in the denser networks (and lower variance) likely reflects the greater number of labelled edges available for training, though we did not isolate this effect here. We also note that each configuration is a single simulated dataset and reported variance might reflect difference across random seeds (used for edge-splitting and model-initialization).

### Benchmarking TopGAE using curated scRNA-seq data and against other methods

To benchmark TopGAE performance, we utilized the curated BEELINE datasets^5^ consisting of seven cell types (hESC, hHEP, mDC, mESC, mHSC-E, mHSC-GM, mHSC-L). Each of these curated cell-types were evaluated under two TF-gene selection (all TF+500 highly variable genes, all TFs+1000 HVGs) and across three reference GRNs (cell-type-specific ChIP-seq, non-specific ChIP-seq and STRING-based protein interaction network), resulting in 42 unique configurations. We compared TopGAE with seven similar methods (CNNC^13^, DeepTFni^25^, GNE^26^, DGRNS^14^, GENELink^27^, STGRNS^15^ and GAEDGRN^16^) using mean AUROC and AUPRC, wherein each scRNA-seq was run 20 times per configuration (random 20 seeds 42-61, methods). For equivalent comparison, we followed the same data-splitting strategy and computed results from GAEDGRN^16^ (methods). TopGAE had the tied-highest or highest AUROC in 40 of the 42 dataset comparisons (Fig. 3A, C, E) and similarly tied-highest or highest AUPRC in 38 of the 42 configurations (Fig. 3B, D, F). The four exceptions involved STRING-based protein interaction networks, where GAEDGRN achieved higher AUPRC in hESC and mHSC-E under the TFs+500 setting (0.96 vs. 0.94 and 0.96 vs. 0.95, respectively, Fig. 3F). In mHSC-L, GAEDGRN outperformed TopGAE under TFs+500 (AUROC: 0.99 vs. 0.91, AUPRC: 0.99 vs. 0.93, Fig. 3E-F), under TFs+1000 (AUROC: 0.94 vs. 0.91, AUPRC: 0.95 vs. 0.92, Fig. 3E-F). STGRNS outperformed TopGAE in mHSC-L under TFs+1000 (AUROC: 0.95 vs. 0.91, AUPRC: 0.94 vs. 0.92). Besides four configurations, TopGAE scored 0.91-1.00 across all configurations and outperformed all other methods.

**Figure 3.**
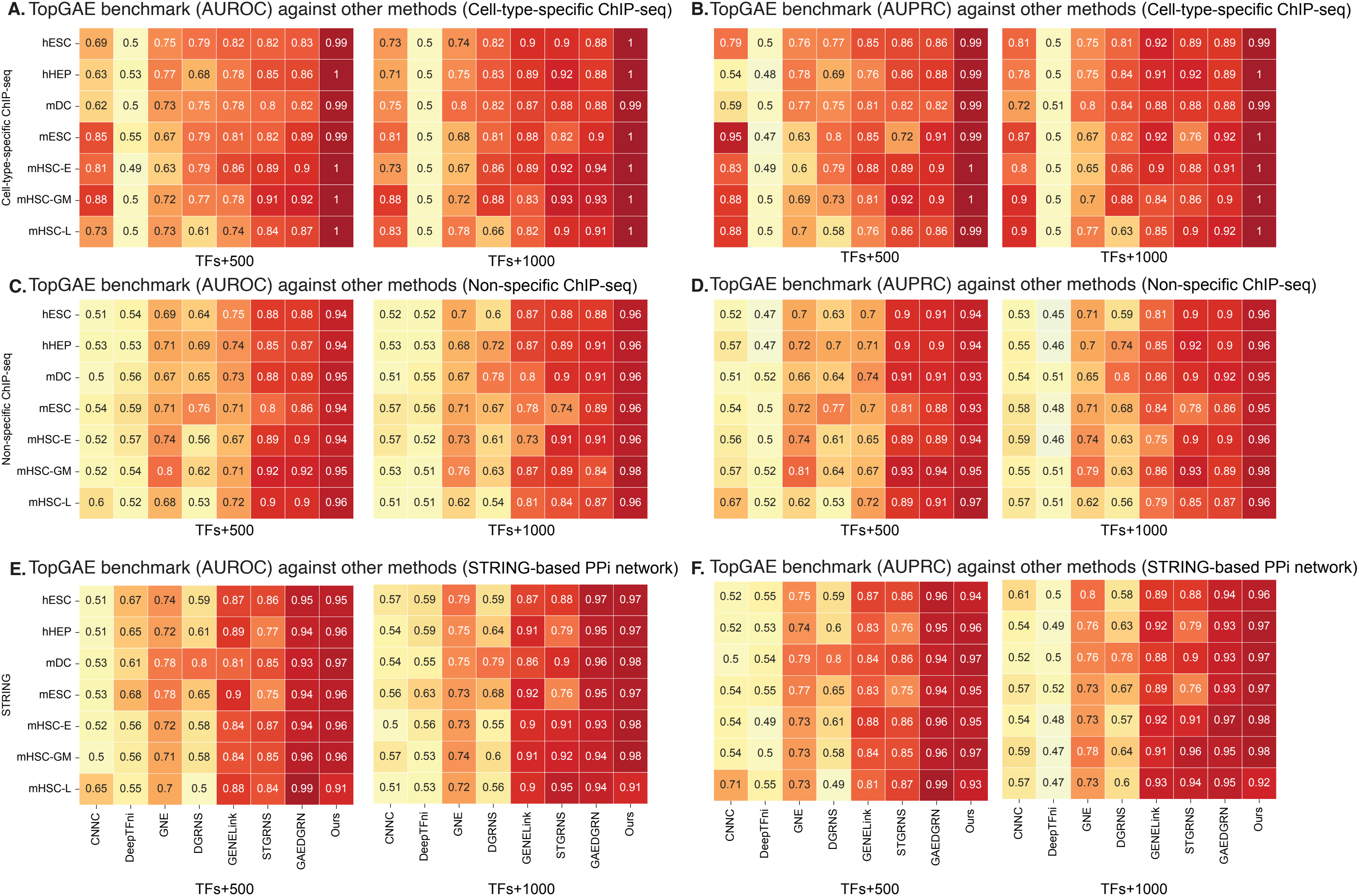
Benchmarking TopGAE against published methods on BEELINE. (A) Mean AUROC of TopGAE and seven methods (CNNC, DeepTFni, GNE, DGRNS, GENELink, STGRNS, GAEDGRN) on seven scRNA-seq datasets (rows) using the 500 or 1,000 most variable genes plus all TFs (TFs+500, TFs+1000) in cell-type-specific ChIP-seq. (B) Same as (A) but mean AUPRC in cell-type-specific ChIP-seq. (C) Mean AUROC of TopGAE and seven methods (CNNC, DeepTFni, GNE, DGRNS, GENELink, STGRNS, GAEDGRN) on seven scRNA-seq datasets (rows) using the 500 or 1,000 most variable genes plus all TFs (TFs+500, TFs+1000) in non-specific ChIP-seq. (D) Same as (C) but mean AUPRC in non-specific ChIP-seq. (E) Mean AUROC of TopGAE and seven methods (CNNC, DeepTFni, GNE, DGRNS, GENELink, STGRNS, GAEDGRN) on seven scRNA-seq datasets (rows) using the 500 or 1,000 most variable genes plus all TFs (TFs+500, TFs+1000) in STRING-based PPi. (F) Same as (E) but mean AUPRC in STRING-based PPi. Values shown are means of 20 runs (seeds 42-61) on held-out test edges, with balanced negatives sampled from all absent gene pairs.

We observed that TopGAE performance was linked to underlying reference network, with highest in cell-type-specific ChIP-seq (AUROC/AUPRC: 0.99-1.00, Fig. 3A-B), then for non-specific ChIP-seq (AUROC/AUPRC: 0.93-0.98, Fig. 3C-D) and last for STRING (AUROC/AUPRC: 0.91-0.98, Fig. 3E-F). While the cell-type-specific edges were measured and curated in the profiled cell type, the non-specific ChIP-seq and STRING edges are pooled from different tissues and indirect associations; many of interactions might not be active in the assayed cells. It is important to also note that these configurations also include differences in TF-network size and degree distribution, which might contribute to the underlying model performance.

We next tested the sensitivity of TopGAE to dataset-size by comparing all cells (100%) to randomly subsampled (75%, 50%, 20%, 10% cells) and computed performance (five runs per fraction, 5 seeds 42-46; Fig. S2A-F). In cell-type-specific networks, TopGAE achieved similar performance between 100% and 10% cells (AUROC/AUPRC: 0.99-1.00) across both TF+500 and TF+1000 configurations. In non-specific ChIP-seq and STRING networks, subsampling from 100% to 10% cells resulted in marginally decreased performance (AUROC:0.85-0.98, AUPRC: 0.88-1.00), across both TF+500 and TF+1000 configurations. The high performance even with significantly subsampled cells suggests that the much of the signal is derived from reference GRN than from expression (see Discussion).

We also tested sensitivity of TopGAE to GRN edges by comparing all edges (100%) to randomly subsampled (75%, 50%, 20%, 10% cells) and computed performance (five runs per fraction, seeds 42-46; Fig. S3A-F). With cell-type-specific networks, TopGAE achieved good performance with 10% edges (AUROC/AUPRC: 0.97-1.00) across both TF+500 and TF+1000 configurations. In non-specific ChIP-seq and STRING networks, subsampling from 100% to 10% cells resulted in decreased performance (AUROC:0.72-0.98, AUPRC: 0.71-0.98), across both TF+500 and TF+1000 configurations. We list the model performance comparison, cell subsampling, and network subsampling per run in Table. S2.

### TopGAE evaluation of transcriptional responses upon TF perturbation

We evaluated TopGAE performance in human embryonic stem cell (hESC) data upon TF perturbation using CRISPRi knockdown (Virtual Cell Challenge^22^) and TF-overexpression (Human TFAtlas^23^).

First, we analyzed dataset containing 13 TF perturbations and one control (17,179 cells, 17,430 genes, Fig. S4A). Although number of cells across controls and TF-knockdown varied, we observed robust reduction of targeted TF in its knockdown cells (Fig. S4B). This was better visualized with fold-change relative to non-targeting control (Fig. S4C). We initialized TopGAE with a baseline hESC ChIP-seq prior (sc-MO-GRN-DB^28^). Since there is no paired TF-binding data post-perturbation (only scRNA-seq post-perturbation), we computed differential expression (DE) between perturbed TF and non-targeting control as a metric (|log2FC| ≥ 0.25, p-value < 0.05, methods) for labelling perturbed TF’s outgoing edges as positive and calculating TopGAE performance. The DE could include indirect effects *i.e.* If TF-A regulates TF-B, which regulates downstream gene (gene C); these downstream gene can be DE but without an edge between TF-A and gene C. Since this would cap the maximum performance (AUROC, AUPRC) of any method, we compared TopGAE against unperturbed ChIP-seq prior (scored against same DE-labels). We evaluated two model settings using, (i) edges where candidate targets are not linked to the perturbed TF in the training prior (‘Unseen’, Fig. 4A, Table S3) and (ii) edges where all candidate targets (Fig. S6A, Table S3). In the unseen setting, TopGAE performance exceeded the prior GRN in 11 of 13 knockdowns. As the AUPRC is computed against a random ranking (with equal number of evaluated DE-targets), its more sensitive to overlap in DE genes (DE-Prevalence, Fig. S4D). Looking into two TFs with near zero AUPRC, both TCF3 (AUPRC-prior: 0.006 vs AUPRC-TopGAE: 0.004 in TopGAE) and RFX5 (AUPRC-prior: 0.013 vs AUPRC-TopGAE: 0.005) had very few DE genes (TCF3: 40genes, RFX5: 15genes, Fig. S4D). In the seen setting, the TopGAE performance was largely similar to unseen setting.

**Figure 4.**
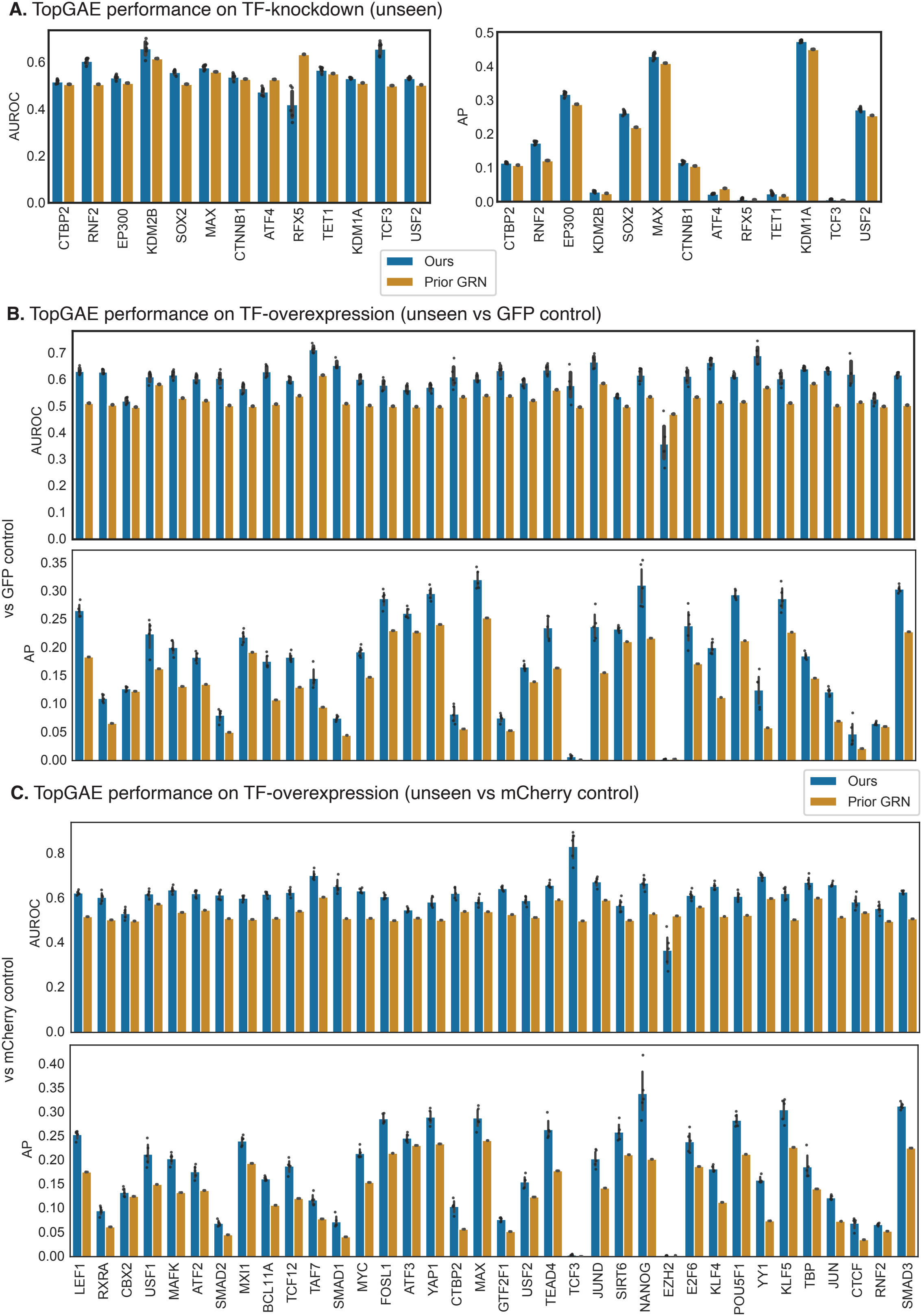
Agreement of TopGAE scores with perturbation-induced differential expression in hESCs. (A) AUROC and AUPRC of TopGAE (blue) and the unperturbed ChIP-seq prior (prior GRN) for ranking the outgoing candidate targets of each perturbed TF against DE genes (|log_2_FC| ≥ 0.25, adj-P < 0.05) in CRISPRi knockdown of 13 TFs against non-targeting control cells. The unseen setting that excludes targets already linked to the TF in the training prior. Bars show means over five runs, points individual runs and error bars standard deviation (B) Similar to (A) but in overexpression of 36 TFs against GFP control cells (TFAtlas) (C) Similar to (B) but in overexpression of 36 TFs against mCherry control cells

We next analyzed dataset containing 36 TF perturbations with GFP and mCherry controls (36,819 cells, 23,413 genes, Fig. S5A). Similar to TF-knockdown, the number of cells varied across controls and TF-overexpression, but we observed robust increase of targeted TF expression (Fig. S5B), and when comparing against GFP (Fig. S5C) and mCherry controls (Fig. S5D). We tested both unseen and seen setting across TF-overexpression and TopGAE performance exceeded prior GRN in 35 of 36 TF-overexpression scRNA-seq datasets when compared against either GFP (Fig. 4B, Table S3) or mCherry (Fig. 4C) in unseen or seen data (Fig. S6B-C, Table S3). The poor performance in EZH2 was due to few DE genes (w.r.t GFP: 28genes, w.r.t mCherry: 23genes, Fig. S5E-F). Similarly, TCF3 in the TF-overexpression data also have few DE genes (w.r.t GFP: 10genes, w.r.t mCherry: 4genes, Fig. S5E-F). Overall, these findings show that TopGAE outperforms the prior-alone network in ranking unseen perturbation-responsive genes and captures targets not linked to the perturbed TF in the prior.

## Discussion

We present TopGAE, a graph autoencoder for directed GRN inference that independently measures two TF-target edge properties (i) apportioned influence between TF and targets (number of edges) and (ii) strength of TF-target edge. By keeping TF and target roles distinct, TopGAE utilizes both TF-target and target-TF information feedback, using structural descriptors of the prior network through residual gates; and is trained with a masked expression reconstruction objective. Within the model training, we establish the individual components (graph attention^29^, residual gating^30^, centrality features^24^, asymmetric embeddings^18,19^, masked feature reconstruction^31^), and these collectively contribute around an edge-level decomposition. It is important to note that while we incorporate S1-score, S2-score, structural gates, reverse channel and reconstruction loss, we have not systematically ablated them to define which component drives model performance. As a transductive model, TopGAE is here applied to a reference network from fixed gene set. The edges carry no sign, because S1-score and S2-score carry positive weights and do not distinguish activation from repression. We anticipate future versions will expand on model design and improve performance.

On simulated data with reference GRNs in a single cell-type, TopGAE achieved good performance (AUROC, AUPRC) in recovering held-out TF-gene edges across different trajectories (bifurcating, branching, converging, cycling, linear and trifurcating). Using synthetic GRNs with three different TF-edge density across five cell-types, TopGAE also reliably recovered underlying GRNs with different performance across TF-target densities. We note that in first synthetic data (single cell-type), TopGAE uses both scRNA-seq expression and prior TF-target GRN network for recovering GRNs. However, in the synthetic multi cell-type data with different TF-target densities, TopGAE was run after removing HITS structural feature to ensure model doesn’t overfit to TF-target densities alone. Extending to curated scRNA-seq dataset across 42 unique configurations, TopGAE recovered held-out interactions in 38 of 42 configurations. While its performance was good, some aspect of this benchmark should be carefully interpreted. Since the negatives edges are sampled from all absent gene pairs and gene-to-gene edges (instead of gene-TF) have no outgoing positive edges; the model could have performed well by simply identifying and training on TFs alone. We use degree-based descriptors, which are also used in other methods^15,16,27^ that suffer from well documented degree bias in link-prediction benchmarks^32^. Across curated scRNA-seq datasets, TopGAE could also recover held-out edges from partially known network and underlying topology at randomly subsampled cells (10%-75%) and GRN edges (10%-75%) across cell-type-specific networks. A future work will be comprehensive comparison of TF-restricted negatives and degree-only baselines to better quantify TopGAE robustness in recovering GRN topology from expression-alone.

TopGAE analysis of TF-perturbation datasets asks a different question: whether TF-associated genes edges are enriched or depleted upon TF perturbation? Our results demonstrate that TopGAE improves on the ChIP-seq prior across most TF-knockdown and TF-overexpression datasets, with modest agreement and high variability between TFs. This is expected as DE genes can include indirect effects and a binary ChIP-seq prior would be a weak comparator for TF-candidates not observed in data. Furthermore, ChIP-seq binding can occur independent of underlying regulation and cell-type responses which are context-dependent within individual cells. We therefore see TopGAE also as a useful approach to prioritize responsive from non-responsive targets post TF-perturbation for follow up validation, which can be indirect regulatory edges. Finally, incorporating single-cell chromatin accessibility or sc-multiome data can improve and restrict candidate edges to accessible regulatory element, whereas adding RNA velocity (pseudotime) can inform the reverse channel and the reconstruction objective along developmental trajectories.

## Declarations

### Data and Code Availability

The methods and supplementary tables contain the full data sources that were analysed in the current study. The TopGAE code, methods and scripts to reproduce the analysis, figures on synthetic data and TF-perturbation data can be found at GitHub repository: https://github.com/Natarajanlab/TopGAE.

### Author contributions

SP performed the analysis, with inputs from KN. KN wrote the manuscript.

## Acknowledgement

The research in the KN lab is supported by the AAIR charity, Kerkut Trust, DatlaLab and BioFAIR (PP25-038). We thank members of the lab for reading the manuscript and providing valuable feedback.

## Methods

### Study design and problem formulation

TopGAE reconstructs GRNs from single-cell expression profiles and a partially observed reference network. The task is transductive link prediction: expression is available for all genes during training and validation and test edges are excluded from the message-passing graph. Evaluation therefore measures recovery of missing interactions among observed genes, not generalisation to new genes or conditions.

Let *X* ∈ ℝ*^N^*^×*C*^ be the expression matrix of *N* genes in *C* cells, with rows x*_i_* and *A* ∈ {0,1}*^N^*^×*N*^ the reference adjacency matrix, where *A_i_*_j_ = 1 denotes an interaction from gene *i* (the TF, source role *s*) to gene *j* (the target, role *t*). Every gene has both roles. The hidden width was *H* = 64 and the latent dimension *d* = 32.

### BEELINE Data

We used seven single-cell RNA sequencing (scRNA-seq) datasets from the BEELINE benchmark^5^, representing the following cell types: (i) human embryonic stem cells (hESC); (ii) human mature hepatocytes (hHEP); (iii) mouse dendritic cells (mDC); (iv) mouse embryonic stem cells (mESC); (v) mouse hematopoietic stem cells with erythroid-lineage differentiation (mHSC-E); (vi) mouse hematopoietic stem cells with granulocyte-monocyte-lineage differentiation (mHSC-GM); and (vii) mouse hematopoietic stem cells with lymphoid-lineage differentiation (mHSC-L). For each cell type, three types of ground-truth gene regulatory networks (GRNs) were considered, derived from STRING database, non-specific ChIP-seq data and cell-type-specific ChIP-seq data. As in Pratapa et al. (2020)^5^, the 500 or 1,000 most significantly varying genes were taken together with all the TFs for each of the GRN for each of the cell types resulting in 42 configurations. The preprocessed data were used as provided apart from the standardisation below^27^ and the raw datasets are available at https://doi.org/10.5281/zenodo.3378975.

### Benchmark Methods

For the different GRN inference methods, we consolidated reported results from GAEDGRN (which runs these methods) using the curated scRNA-seq datasets and identical train/validation/test (85%/5%/10%) splits techniques. The comparison were performed on same dataset and same partitioning settings. To further account for potential variability due to random partitioning, we ran TopGAE 20-times using different random seeds (42-61) and report the mean performance across these runs. This helps ensure that our results are not unduly influenced by a particular random seed or data partition.

### Perturbation Data

TF overexpression data were collected from the human TFAtlas^23^ and CRISPR interference (CRISPRi)-mediated TF knockdown data in H1 human embryonic stem cells (hESCs) from the Arc Institute Virtual Cell Challenge (VCC 2025)^22^. The unperturbed hESC ChIP-seq prior (96 TFs, 27,386 genes) came from sc-MO-GRN-DB^28^. The ChIP-seq prior comprised 96 transcription factors and 27,386 genes.

The merged CRISPRi training, validation and test sets contained 491,046 cells and 18,080 genes, with perturbations of 300 genes and a control. Perturbed genes were matched to the TFs in the ChIP-seq prior (13 TFs) and only cells carrying these perturbations or the control were kept (17,179 cells, 17,430 genes). Data is available at https://console.cloud.google.com/storage/browser/arc-institute-virtual-cell-atlas/virtual-cell-challenge/2025.

The TFAtlas file (GSE217460_210322_TFAtlas_subsample_raw.h5ad.gz) contained 671,453 cells and 37,528 genes, with overexpression of 1,714 TFs and two controls (GFP and mCherry). After matching to the TFs in the prior and removing perturbations with fewer than 100 cells, 36 TF perturbations remained (36,819 cells, 23,413 genes). The dataset is available from GEO (GSE217460).

Differential expression was computed per perturbation with the Wilcoxon rank-sum test in Scanpy^33^ (scanpy.tl.rank_genes_groups, method=’wilcoxon’). Each of the 13 knockdowns was tested against the non-targeting control and each of the 36 overexpressions against GFP and against mCherry. Data was log1p transformed before DE computation and training. The DE result is in Table S3.

### Perturbation Analysis

The model was trained on each post-perturbation dataset using the ChIP-seq prior as the prior network. For each perturbation, genes were labelled as differentially expressed (DE) relative to the control using |log2FC| ≥ 0.25 and adjusted p-value < 0.05. Candidate outgoing edges from the perturbed TF were labelled positive if their target genes were DE. We compared model logits and the ChIP-seq prior against these binarized DE labels, evaluating both all edges (overall network) and unseen edges (excluding training edges). Each experiment was repeated five times and AUROC and AUPRC were computed for both settings.

### Simulated Data

Two synthetic datasets were generated with dyngen^20^ and SERGIO^21^. For dyngen, six predefined backbones (bifurcating, branching, converging, cycling, linear and trifurcating) were simulated with 1,000 cells, 500 target genes and 500 housekeeping genes each; the number of TFs followed from the number of regulatory modules in the backbone.

For SERGIO, low-, medium– and high-density networks were generated with 5-10, 20-30 and 50-60 targets per TF. Each network had 60 TFs and 550 target genes. The number of targets per TF was drawn uniformly from the stated range, with extra assignments so that every target gene had a regulator. The dissociation constant (K) and Hill coefficient were fixed at 2.5 and 2.0. Basal expression was generated for five cell types. The 60 TFs were divided into housekeeping (20%), random (30%) and cell-type-specific (50%) TFs. Housekeeping TFs had stable expression across cell types and random TFs variable basal expression; cell-type-specific TFs were expressed mainly in one cell type, with minimal expression in other cell types and limited expression in the neighbouring one. We simulated expression for 1,000 cells across five cell-type bins (noise parameter 1, decay parameter 0.8, sampling state 15). Outlier effects, library-size variation and gene-level dropout were added and the output was converted to UMI counts. The scRNA-seq counts were normalised and log-transformed before training.

### Input preprocessing

Expression matrices had genes as rows and cells as columns. Duplicate and self-interactions were removed and interactions were kept only if both genes were in the expression matrix. All genes of the matrix were kept in the candidate universe, including genes without reference interactions. Reference interactions were binary and directed, without added reverse edges. Expression was standardised within each cell across genes,

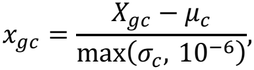

where *μ_c_* and *σ_c_* are the mean and population standard deviation over genes in cell *c*. Standardisation was applied once to unique genes before the source and target inputs were built.

### Edge partitioning

We used a GAEDGRN-like global edge-partitioning protocol^16^. For a reference network with *E* non-self positive edges, ⌊0.05*E*⌋ were assigned to validation, ⌊0.10*E*⌋ to test and the rest to training. Negatives were drawn uniformly without replacement from off-diagonal gene pairs absent from the full reference matrix. *E* distinct negatives were drawn and allocated so that each partition had equal numbers of positives and negatives and they were kept fixed during training. The candidate universe was all ordered gene-gene pairs and was not restricted to TF sources; because most genes have no outgoing positive edges, this is easier than TF-restricted sampling.

Partitions were checked for label consistency, absence of self-pairs, uniqueness within partitions and absence of overlap between training, validation and test sets. Only training positives formed the message-passing graph and the structural descriptors; the full reference matrix was used for labels and to exclude known positives from the negative pool. The two directions of a gene pair were separate examples and could fall into different partitions. Training positives were both message-passing edges and supervision targets; validation and test edges were never in the message-passing graph.

### Structural descriptors and gating

Four descriptors were computed per gene from the training-positive graph: log out-degree, log in-degree and the HITS hub and authority scores^24^. With *B* the training-positive adjacency matrix and **h**^(0)^ a uniform unit-norm vector, HITS was iterated as

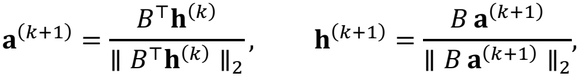

for at most 100 iterations or until the maximum absolute change in **h** was below 10^−7^. The descriptor of gene *i* was

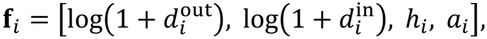

with each column divided by its maximum across genes (floor 10^−12^). Descriptors were computed once per split and held fixed.

Expression of each gene was projected into role-specific representations,

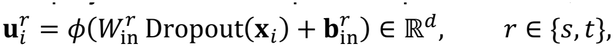

where *φ* is a leaky ReLU (negative slope 0.1) and the input dropout rate was 0.2. A role-specific multilayer perceptron (one hidden layer of width *d*, SiLU) combined the embedding and descriptor into a scalar gate,

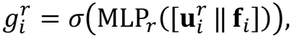

which modulated the embedding as

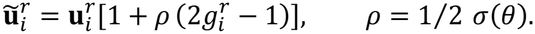

*θ* is a trainable scalar initialised at −2, so *ρ* ∈ (0,0.5) and starts near 0.06.

### Dual-score message passing

For each training edge (*i* → *j*), a pair representation was built from the gated source and target embeddings and their element-wise product,

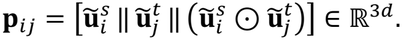

Two separate multilayer perceptrons (one hidden layer of width *d*, SiLU) gave

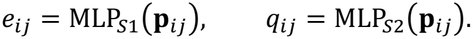

S1 is normalised over the incoming TFs N_in_(*j*) of target gene *j* and S2 is a bounded modulation,

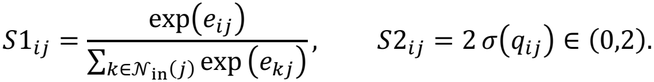

Neither score encodes activation or repression. Messages to targets were aggregated as

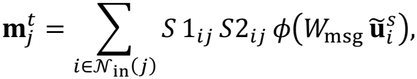

and the target representation was

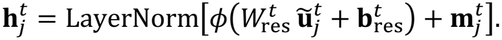

In the reverse direction, the S1 logits were normalised over the outgoing targets N_out_(*i*) of each TF,

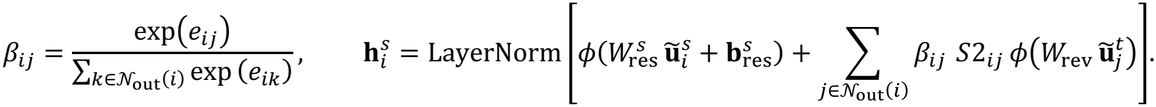

The reverse pass updates only source representations and adds no reciprocal positive labels. *W*_msg_ and *W*_rev_ had no bias. The code has switches to disable the structural gates, S1, S2 and the reverse pass; no ablations are reported here.

### Latent representation and decoding

One dual-score layer was followed by separate linear projections into source and target latent spaces,

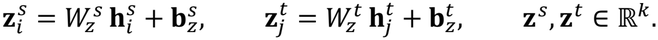

An asymmetric bilinear decoder gave the logit of each candidate pair,

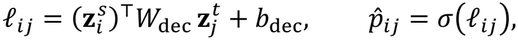

so that (*i* → *j*) and (*j* → *i*) can score differently. Predictions are decoder logits; S1 and S2 are defined only on training edges and are not used for held-out pairs.

### Masked expression reconstruction

At each epoch about 20% of the unique genes were drawn without replacement and their standardised expression was set to zero in both roles, so that a masked gene could not be recovered through its other role. The masked input went through a second encoder pass with the same parameters and the training-positive graph. A shared decoder (linear *d* → *H*, SiLU, linear *H* → *C*) reconstructed the original expression of the masked genes, following the masked-feature idea of graph autoencoders^31^. Two losses were implemented but SCE was used in the final model: mean squared error,

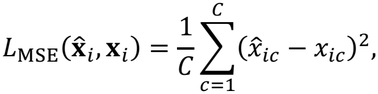

and squared cosine error,

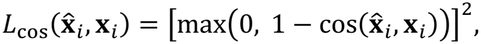

with a constant of 10^−8^ in the cosine and a fall-back to MSE for target vectors with norm of at most 10^−8^. As every gene occurs in both roles, the loss was averaged over roles and over the masked set ℳ:

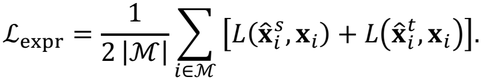

### Training and model selection

Link prediction was trained with binary cross-entropy on the fixed, balanced training set D_train_ of positive and negative pairs, computed from logits,

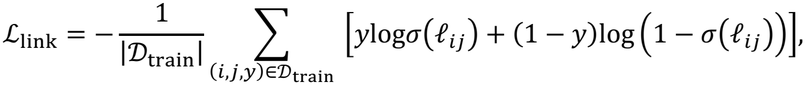

with total loss

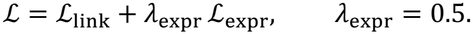

The link loss used an unmasked encoder pass and the expression loss the masked pass; dropout stayed active in both. With *λ*_expr_ = 0 the second pass was skipped. Parameters were optimised with AdamW (learning rate 5 × 10^−4^, weight decay 5 × 10^−4^) for up to 2,000 full-graph epochs with gradient-norm clipping at 5.0 and no edge dropout. Validation AUPRC was computed every five epochs and at the last epoch. Training stopped after 50 consecutive validation checks without improvement and the checkpoint with the best validation AUPRC was restored. Test metrics were computed once, after model selection.

### Evaluation

AUROC and AUPRC were computed with scikit-learn^34^ directly from decoder logits, which avoids ties from sigmoid saturation. AUROC measures how well TopGAE ranks positive edges over negative edges across all thresholds, whereas AUPRC measures how well the TopGAE’s positive edge predictions are. We performed experiments were repeated with seeds 42-46, except BEELINE benchmarking (20 runs, seeds 42-61). We report median performance and standard deviation for synthetic data over different runs, and mean performance with sample standard deviations over different runs for curated scRNA-seq, TF-knockdown and TF-overexpression data. The seed sets the edge partition, negative sampling and initialisation, so variation between runs includes variation in the data split. TopGAE was implemented in Python with PyTorch^35^, NumPy and pandas.

**Supplementary Figure 1.**
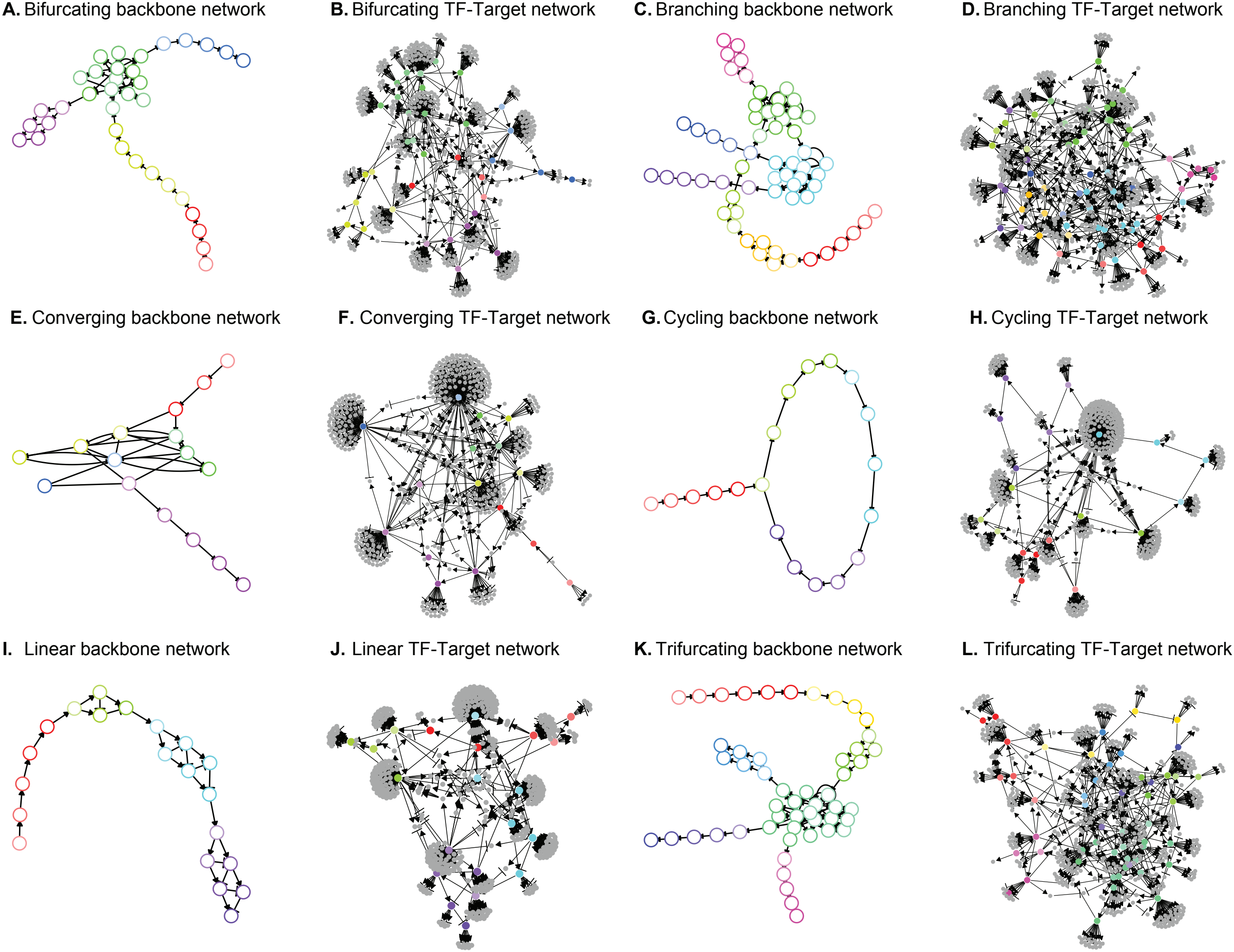
Simulated dyngen backbones and TF-target networks. (A) Simulated scRNA-seq using Dyngen bifurcating topology and backbone network. (B) TF-target network used for simulating bifurcating topology. (C) same as (A) backbone network for Branching topology (D) same as (B) TF-target network for Branching topology (E) same as (A) backbone network for Converging topology (F) same as (B) TF-target network for Converging topology (G) same as (A) backbone network for Cycling topology (H) same as (B) TF-target network for Cycling topology (I) same as (A) backbone network for Linear topology (J) same as (B) TF-target network for Linear topology (K) same as (A) backbone network for Trifurcating topology (L) same as (B) TF-target network for Trifurcating topology

**Supplementary Figure 2.**
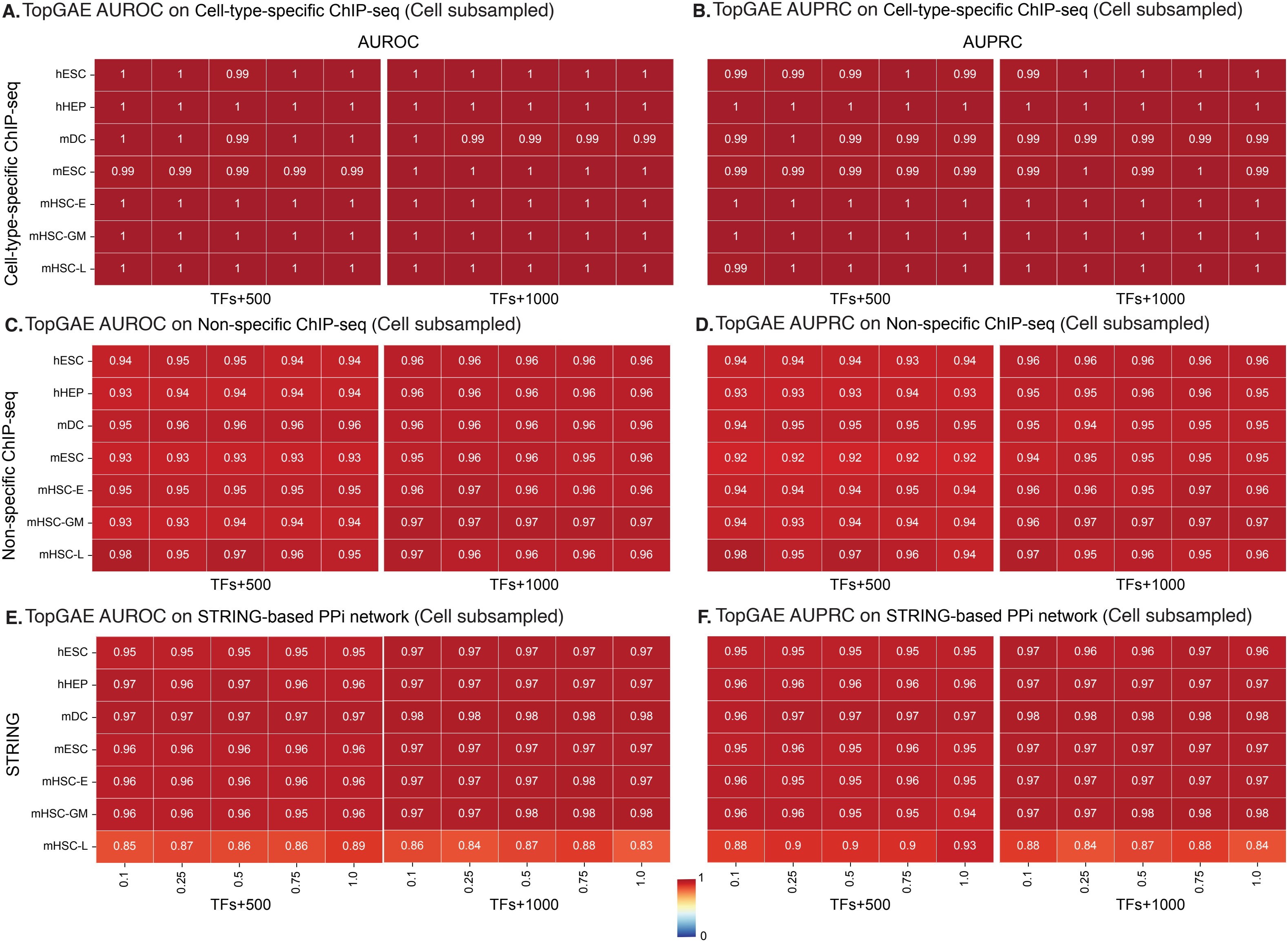
Effect of the number of cells on TopGAE performance in BEELINE data. (A) Mean AUROC of TopGAE upon cell subsampling (10%, 20%, 50%, 75%, 100%) using the 500 or 1,000 most variable genes plus all TFs (TFs+500, TFs+1000) in cell-type-specific ChIP-seq. (B) Same as (A) but mean AUPRC upon cell subsampling (10%, 20%, 50%, 75%, 100%) in cell-type-specific ChIP-seq. (C) Mean AUROC of TopGAE upon cell subsampling (10%, 20%, 50%, 75%, 100%) using the 500 or 1,000 most variable genes plus all TFs (TFs+500, TFs+1000) in non-specific ChIP-seq. (D) Same as (C) but mean AUPRC upon cell subsampling (10%, 20%, 50%, 75%, 100%) in non-specific ChIP-seq. (E) Mean AUROC of TopGAE upon cell subsampling (10%, 20%, 50%, 75%, 100%) using the 500 or 1,000 most variable genes plus all TFs (TFs+500, TFs+1000) in STRING-based PPi. (F) Same as (E) but mean AUPRC upon cell subsampling (10%, 20%, 50%, 75%, 100%) in STRING-based PPi. Values shown are means of 5 runs (seeds 42-46) on held-out test edges, with balanced negatives sampled from all absent gene pairs.

**Supplementary Figure 3.**
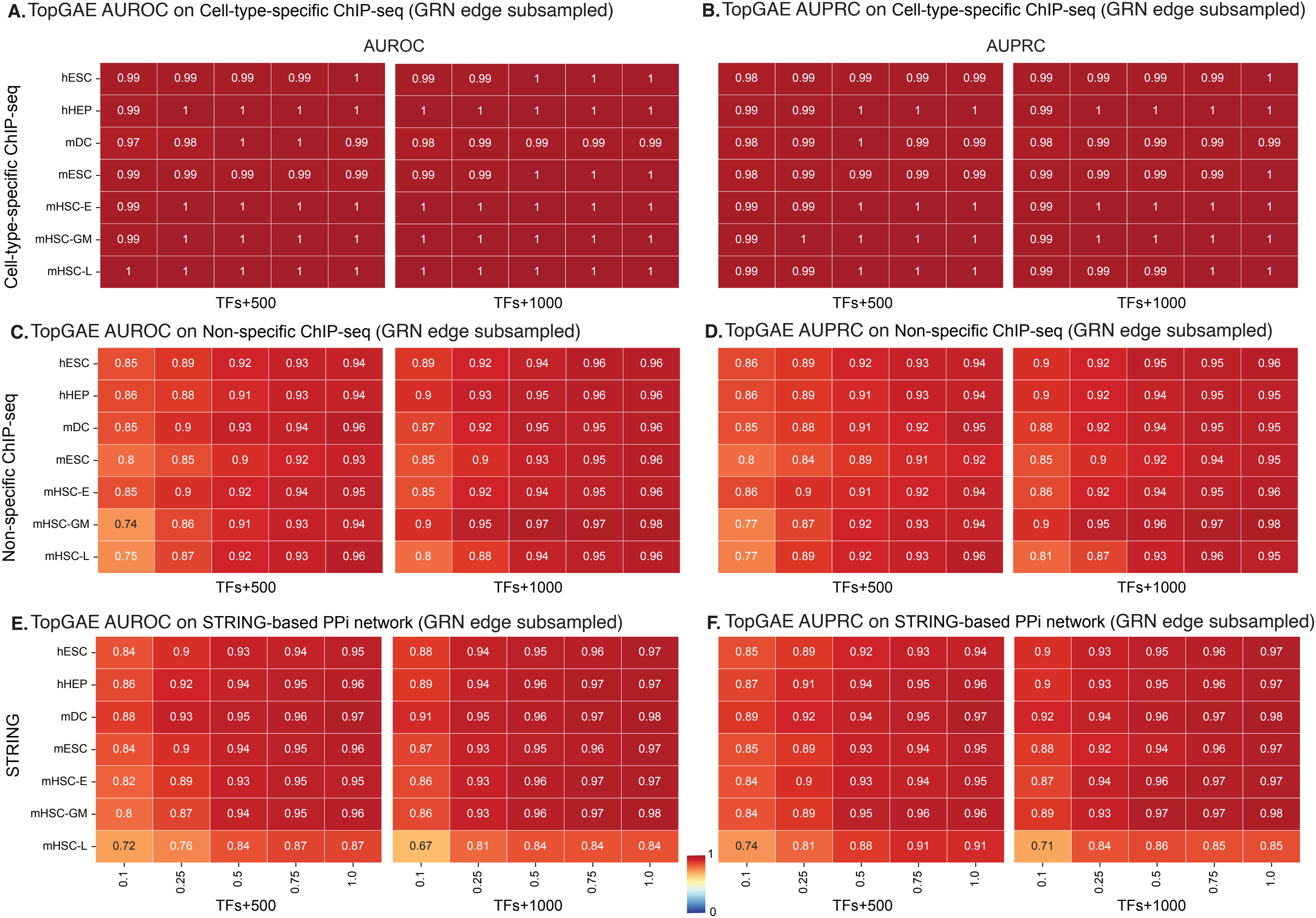
Effect of the completeness of the reference network on TopGAE performance in BEELINE data. (A) Mean AUROC of TopGAE upon GRN-edge subsampling (10%, 20%, 50%, 75%, 100% of the training-positive edges) using the 500 or 1,000 most variable genes plus all TFs (TFs+500, TFs+1000) in cell-type-specific ChIP-seq. (B) Same as (A) but mean AUPRC in cell-type-specific ChIP-seq. (C) Mean AUROC of TopGAE upon GRN-edge subsampling (10%, 20%, 50%, 75%, 100% of the training-positive edges) using the 500 or 1,000 most variable genes plus all TFs (TFs+500, TFs+1000) in non-specific ChIP-seq. (D) Same as (C) but mean AUPRC in non-specific ChIP-seq. (E) Mean AUROC of TopGAE upon GRN-edge subsampling (10%, 20%, 50%, 75%, 100% of the training-positive edges) using the 500 or 1,000 most variable genes plus all TFs (TFs+500, TFs+1000) in STRING-based PPi. (F) Same as (E) but mean AUPRC in STRING-based PPi. Values shown are means of 5 runs (seeds 42-46) on held-out test edges. Validation and test edges were not changed.

**Supplementary Figure 4.**
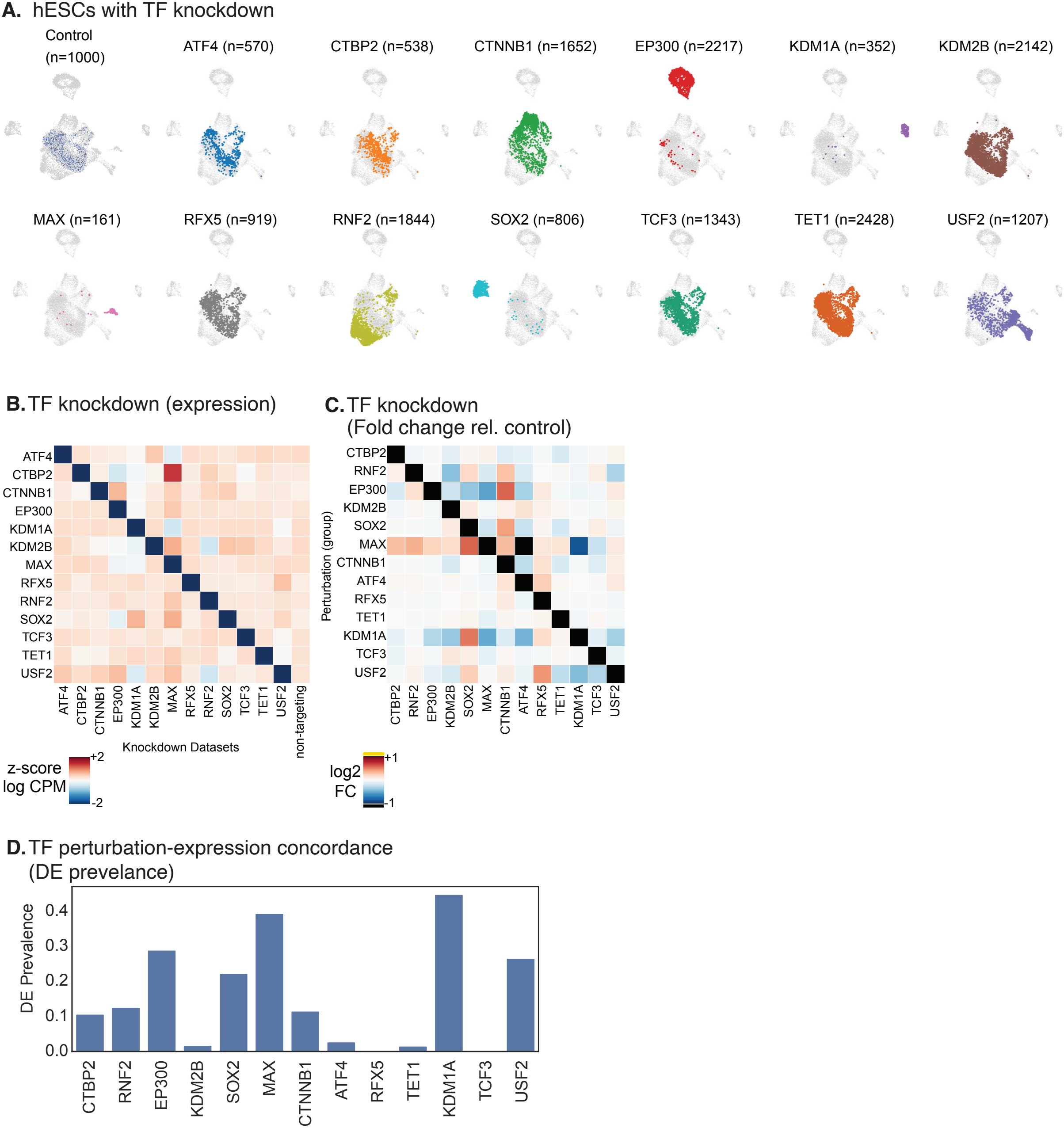
CRISPRi TF knockdown dataset. (A) Low-dimensional UMAP visualization of single hESCs colored by control (non-targeting) and upon TF-knockdown. Cells per group are also listed. (B) Mean expression of TF-knockdown alongside non-targeting control cells (columns), as z-scored log CPM. The dark-blue on the diagonal marks reduced expression of the targeted TF in its own knockdown. (C) Log_2_ fold change of each gene (columns) in each perturbation group (rows) relative to control cells. (D) DE prevalence in each knockdown group.

**Supplementary Figure 5.**
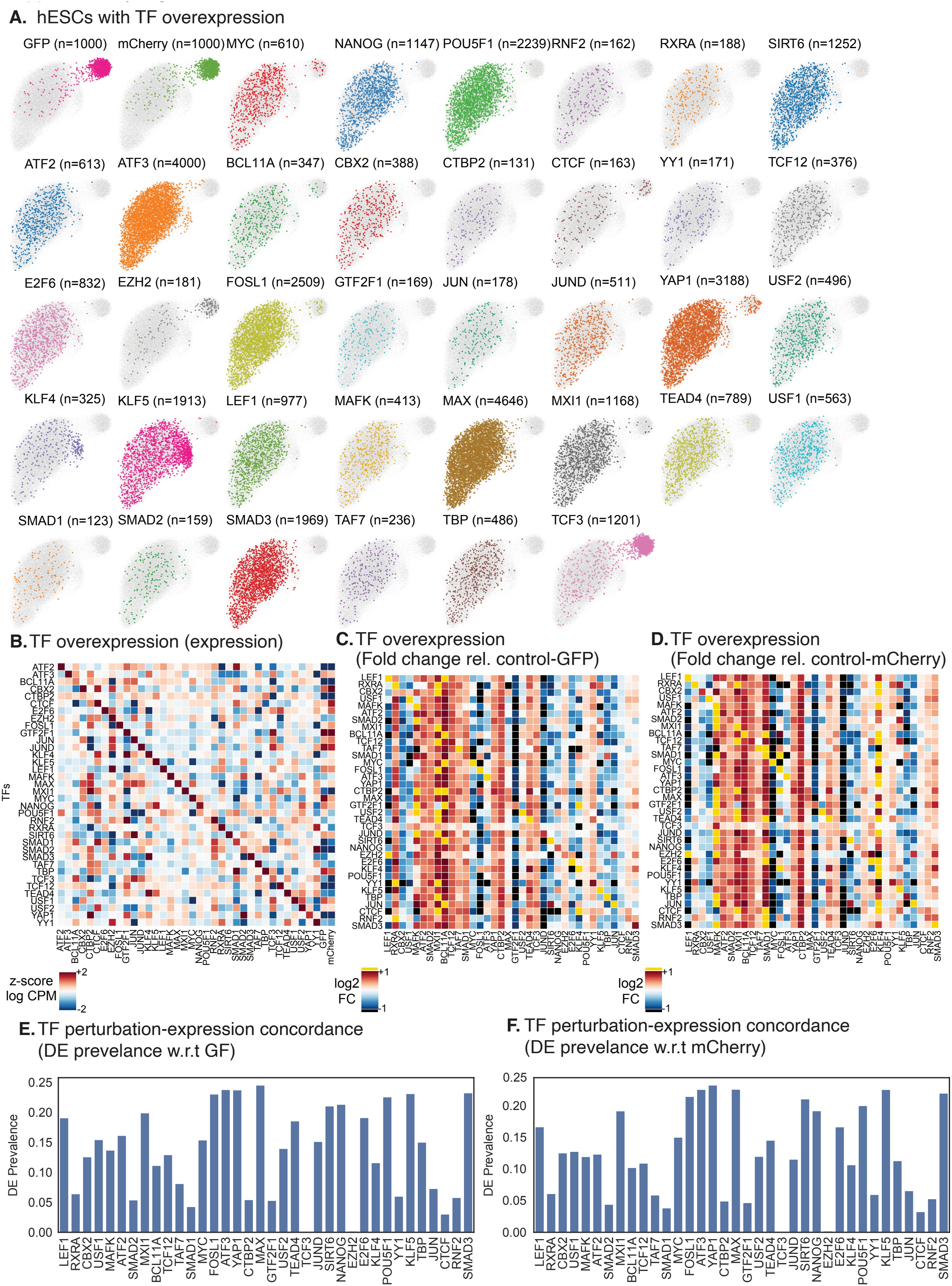
TFAtlas TF overexpression dataset. A) Low-dimensional UMAP visualization of single hESCs colored by control (non-targeting) and upon TF-overexpression. Cells per group are also listed. (B) Mean expression of TF-overexpression alongside control cells (GFP, mCherry, columns), as z-scored log CPM. The dark-blue on the diagonal marks increased expression of the targeted TF in its own overexpression. (C) Log_2_ fold change of each gene (columns) in each perturbation group (rows) relative to control GFP cells. (D) Log_2_ fold change of each gene (columns) in each perturbation group (rows) relative to control mCherry cells. (E) DE prevalence in each TF-overexpression group relative to control GFP cells. (F) DE prevalence in each TF-overexpression group relative to control mCherry cells.

**Supplementary Figure 6.**
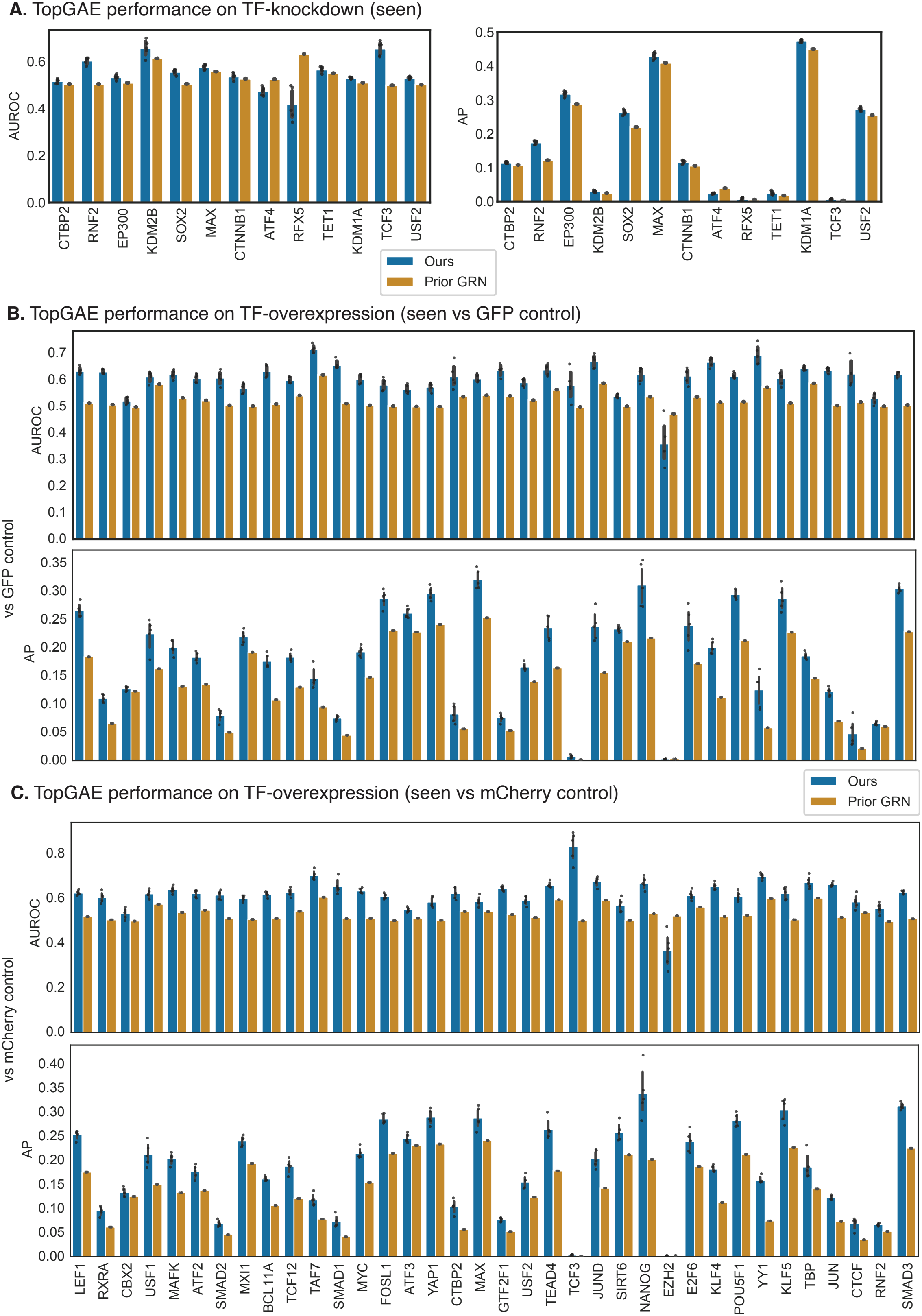
TopGAE performance in the seen setting. (A) AUROC and AUPRC of TopGAE (blue) and the unperturbed ChIP-seq prior (prior GRN) for ranking the outgoing candidate targets of each perturbed TF against DE genes (|log_2_FC| ≥ 0.25, adj-P < 0.05) in CRISPRi knockdown of 13 TFs against non-targeting control cells. The seen setting evaluates all candidate targets of the perturbed TF, including those already linked to it in the training prior. Bars show means over five runs, points individual runs and error bars standard deviation (B) Similar to (A) but in overexpression of 36 TFs against GFP control cells in seen setting (C) Similar to (B) but in overexpression of 36 TFs against mCherry control cells in seen setting

### Supplementary tables

**Table S1.** TopGAE performance on Dyngen and Sergio simulated data for every run.

**Table S2.** TopGAE performance on Beeline data, includes the result on benchmark with other methods, cell sampling, and network sampling.

**Table S3.** TopGAE performance on TF knockdown, and TF overexpression (both w.r.t. GFP and mCherry) data. Includes the DE table for each of the perturbed group with respect to one control for knockdown, and two control for overexpression.

